# Hypoxia Induces Neuronal Cell Death via Mitochondrial Damage and Calcium Dysregulation

**DOI:** 10.64898/2026.12.03.771022

**Authors:** Omkar Palde, Chirag Gala, Vinayak Sharma, Ajay Kumar

**Affiliations:** National Institute of Pharmaceutical Education & Research (NIPER), SAS Nagar, Mohali, India-160062

**Keywords:** Neurosphere, Hypoxia, Mitochondria, Reactive Oxygen Species, Calcium

## Abstract

Ischemic Stroke is a leading cause of adult disability and mortality, driven by oxygen deprivation to brain, leading to neuronal injury. Although hypoxia-induced neuronal damage is well investigated, but the mechanism of mitochondrial dysfunction and calcium dysregulation in 3D systems has not been studied. CoCl_2_ is widely used to induce hypoxia in neurons but it’s mechanism of neuronal injury in 3D neuronal systems remain unclear. Herein, we investigated the biochemical mechanisms of CoCl_2_-induced hypoxic stress using fully differentiated 3D neurospheres. The SH-SY5Y neurospheres containing fully differentiated neurons were subjected to hypoxic stress and underlying changes were investigated. We observed that hypoxia induction induced significant mitochondrial dysfunction, as indicated by increased superoxide and reduced mitochondrial membrane potential. This mitochondrial dysfunction led to increased ROS in the hypoxic neurons. Since, ROS and mitochondrial damage leads to dysregulated calcium influx in neurons, we observed significant increase in calcium influx. Increased calcium signalling is known to induce neuronal impairment and death. We observed similar changes in our study, where elevated calcium levels led to increased neuronal cell death as evaluated by lactate dehydrogenase release and TUNEL staining. In nutshell, this study provides novel mechanistic insights regarding hypoxia-induced neuronal injury in 3D neurospheres to uncover new treatments and therapies for stroke.

## 1. Introduction

Stroke is the main cause of acquired adult disability and mortality worldwide (Chen et al., 2024; Ren et al., 2025). The incidents of stroke have reached 12.2 million, with 6.5 million casualties worldwide. Ischemic stroke alone accounts for almost 80-85% all total stroke cases worldwide, while haemorrhagic stroke is accounted for 10-15% cases and its prevalence is increasing in population as the global population ages (Ahmed et al., 2025). Ischemic stroke is characterized by interrupted cerebral blood flow due to thrombus or embolism, driven by deprivation in oxygen and glucose levels leading to neuronal death, tissue damage and resulting in behavioural changes (Li et al., 2026; McCabe et al., 2026; Qin et al., 2022).

Among the pathological consequences of cerebral ischemia, hypoxia is the condition where cells or tissue doesn’t receive sufficient amount of oxygen for maintaining cellular homeostasis (Della Rocca et al., 2022), it plays a crucial role in initiating a cascade of intracellular events such as disruption of mitochondrial function and reactive oxygen species (ROS) production, oxidative damage and intracellular Ca^2+^ dysregulation resulting in neuronal injury and apoptosis (Ye, 2026). Understanding the molecular mechanisms connecting these events in 3D neuronal systems is essential for investigating their interplay and uncovering potential therapeutic targets against ischemic stroke.

3D neuronal models provide an alternative platform for investigating cellular responses, providing better cell-cell interactions cellular gradients and cellular polarization in comparison to 2D monolayer cultures (Rodrigues Salles et al., 2025). 3D neurospheres provides a platform to investigate hypoxia associated cellular responses. Cobalt Chloride (II) (CoCl_2_) is commonly used chemical hypoxia mimicking agent, as it stabilizes HIF-1α and activates downstream hypoxia-response genes (Jones et al., 2013). Although hypoxia-induced neuronal injury has been widely investigated, but the interconnected molecular mechanisms has not been incompletely understood in three-dimensional systems. In particular, the interplay between CoCl_2_-induced hypoxic stress, oxidative stress, mitochondrial dysfunction, calcium dysregulation and subsequent neuronal cell death has been explored in 3D SH-SY5Y neurosphere.

Therefore, the present study investigates the mechanistic pathways of CoCl_2_-induced hypoxic stress in differentiated 3D SH-SY5Y neurospheres, with particular focus on mitochondrial dysfunction, oxidative stress, intracellular calcium dysregulation and neuronal cell death. By investigating these interconnected intracellular events, this study aims to provide insights into the cellular mechanism associated with hypoxia.

## 2. Methods

### 2.1 Cell Culture

Human cell line, SH-SY5Y (neuroblastoma) was procured from National Centre of Cell Science (NCCS), Pune. The cells were cultured in a humidified incubator at 37ºC and 5% CO_2_ in Dulbecco’s Modified Eagle Medium Nutrient Mixture F-12 (DMEM/F12), supplemented with 10% fetal bovine serum (FBS) and antibiotics. The culture was replenished every third day or whenever required.

### 2.2 Neuronal Differentiation

For differentiation of SH-SY5Y cells, we applied the differentiation protocol of Shipley et al. (Shipley et al., 2016) with minor modifications. In a 96-well plate, SH-SY5Y cells were seeded at density 5000 cells/well and cultured in neural differentiation medium containing 10 μM retinoic acid, 2mM Glutamax and 1% FBS for 6 days with medium changes every alternate day.

### 2.3 3D Neurospheres generation

The SH-SY5Y cells were seeded in ultra-low attachment 96-well plates at a density of 9000 cells/well and maintained in humidified incubator at 37ºC and 5% CO_2_ in DMEM/F12, supplemented with 10% FBS and 1% Penicillin-streptomycin and media was change at day 3. The differentiation was initiated at day 6 by replacing maintenance medium with the differentiation medium as described above for another 6 days.

### 2.4 MTT Assay

3-(4,5-dimethylthiazol-2-yl)-2,5diphenyltetrazolium bromide (MTT) assay was performed as reported previously (Ravi et al., 2023). Briefly, 5000 cells/well were seeded in 96-well plate and treated with CoCl_2_ (50-500 μM) for 48 hours. Thereafter, MTT solution (5mg/mL) was added and incubated for 4 hours in the dark. Further, DMSO was added to dissolve formazan crystals. Plate reader (Thermo fisher) was used to determine absorbance at 570 nm.

### 2.5 Immunostaining

A previously published method was used for immunostaining (Kumar et al., 2020). Neurospheres were fixed with 4% paraformaldehyde and permeabilized using 0.1 % Triton X-100 and blocking with 1% BSA for 1h. Neurospheres were treated with primary antibodies for TuJ1 and vimentin. DAPI was used as nuclear stain and samples were mounted using ProLong Gold Antifade Mount (Invitrogen) and FV5000 Confocal Microscope (Evident) was used to acquire z-stacks of the whole neurospheres.

### 2.6 Establishment of Hypoxic Model

In all experimental conditions, hypoxia was induced using 100 µM CoCl_2_ and serum deprivation.

### 2.7 Hypoxia staining of 3D neurospheres and quantification

Hypoxia was estimated using Image-IT green hypoxia reagent (Invitrogen) reported by us previously (Ravi et al., 2023) at 1 μM conc. for 1 hour at 37ºC. Further, the neurospheres were incubated in either DMEM/F12 with or without CoCl_2_ for 4 hours. The fluorescence of neurospheres was measured using the spectrofluorometer (Revvity) at excitation/emission wavelength of 488/520 nm. A fluorescence microscope (EVOS M3000) was used to capture images.

### 2.8 RNA isolation and qPCR

RNA was isolated using TRIzol reagent and cDNA was synthesized using high-capacity cDNA Reverse Transcription kit (Applied Biosystems). The qPCR was performed using PowerUp SYBR Green Master Mix (Applied Biosystems) on a QIAuant 96 2 Plex (QIAGEN) in a 96-plate format. The fold changes was calculated by the 2^^ -ΔΔCt^ method. The sequence of primers is given in our previously published study (19).

### 2.9 Mitochondrial Superoxide Estimation

Mitosox staining was used to determine mitochondrial superoxides (Vaidya et al., 2022). In brief, before treating neurospheres with MitoSox, neurospheres were rinsed with PBS. The neurospheres were then treated with Mitosox (5 μM) at 37ºC for 30 mins before being rinsed with PBS. The same protocol as MitoSox was used for mitochondrial flux estimation, but here neurospheres were treated with JC-1 (10 μM). After, the fluorescence signals were determined using a spectrofluorometer (Revvity) at excitation/emission wavelength of 562/630 nm. The images were captured using a fluorescence microscope (EVOS M3000).

### 2.10 ROS Estimation

ROS was estimated using the H_2_DCFDA assay, as previously reported (Vaidya et al., 2022). The same procedure as MitoSox was used, but here neurospheres were treated with H_2_DCFDA (10 μM) for 30 mins at 37ºC.

### 2.11 Biochemical Assays

Various antioxidants and oxidative stress markers in supernatant were measure by using previously published protocol (Gala et al., 2025). In a nutshell, malondialdehyde (MDA) formation assay was used to measure lipid peroxides. Superoxide Dismutase (SOD) and catalase levels were measured by the degradation of H_2_O_2_ and NADH oxidation. Further, glutathione (GSH) and nitrite levels were measured.

### 2.12 Fluo-4 AM assay for intracellular calcium measurement

After the CoCl_2_ treatment, the neurospheres were incubated in Fluo-4 AM (Invitrogen) for 45 min at 37ºC in the Hank’s balanced salt solution (HBSS) containing 0.5 mM CaCl_2_. Then, the neurospheres were rinsed with HBSS buffer. Subsequently, fluorescence was measured temporarily using a spectrofluorometer (Revivity) at excitation/emission wavelength of 488/520 nm.

### 2.13 Lactate Dehydrogenase (LDH) Assay

The quantification of LDH in supernatant was performed using LDH kit (Invitrogen), as per manufacturer’s protocol. Briefly, 20 µL of sample was added, followed by 25 µL of substrate buffer and 5 µL of coenzyme [ solution was added. Then, the plate was incubated for 15 min at 37ºC. 25 µL of chromogenic agent was added and another incubation of 15 min at 37ºC. At last, 200 µL of alkali reagent application solution was added and plate was maintained at room temperature for 5 min. A spectrofluorometer (Revvity) was used to measure absorbance at 450 nm.

### 2.14 TUNEL Assay

The TUNEL assay kit (Cell Signaling Technology) was used to perform TUNEL analysis according to manufacturer’s instructions and FV5000 Confocal Microscope (Evident) was used to capture z-stacks of TUNEL+ cells in neurospheres. TUNEL+ cells were counted using Image J.

### 2.15 Statistical Analysis

Statistical analysis was performed using Graph Pad Prism 11 software. The data is represented as mean ± standard deviation. To reveal a significant difference between the compared values, the unpaired t-test and One-way ANOVA were used. In figures, asterisk (*) denote statistical significance as follows: ****P < 0.0001, ***P < 0.001, **P < 0.01, *P < 0.05, as compared with control group.

## 3. Results

### 3.1 Establishment and validation of hypoxia model in 3D Neurospheres

The SH-SY5Y cells were initially cultured in ultra-low attachment plates, where they formed compact spheroids over six days and maintained their spherical morphology (**Fig 1A, upper panel)**. On 6^th^ day, differentiation was initiated by using RA and serum deprivation, slowly they started developing neurite projections. Following six days of serum deprivation and RA treatment, the cells showed longer neurite extensions and more mature neuronal-like phenotype (**Fig S1**). The differentiated SH-SY5Y neurospheres showed positive staining for neuronal markers TuJ1 and vimentin (neuronal progenitors), which demonstrated successful neuronal differentiation (**Fig 1A, lower panel**).

**Figure 1.**
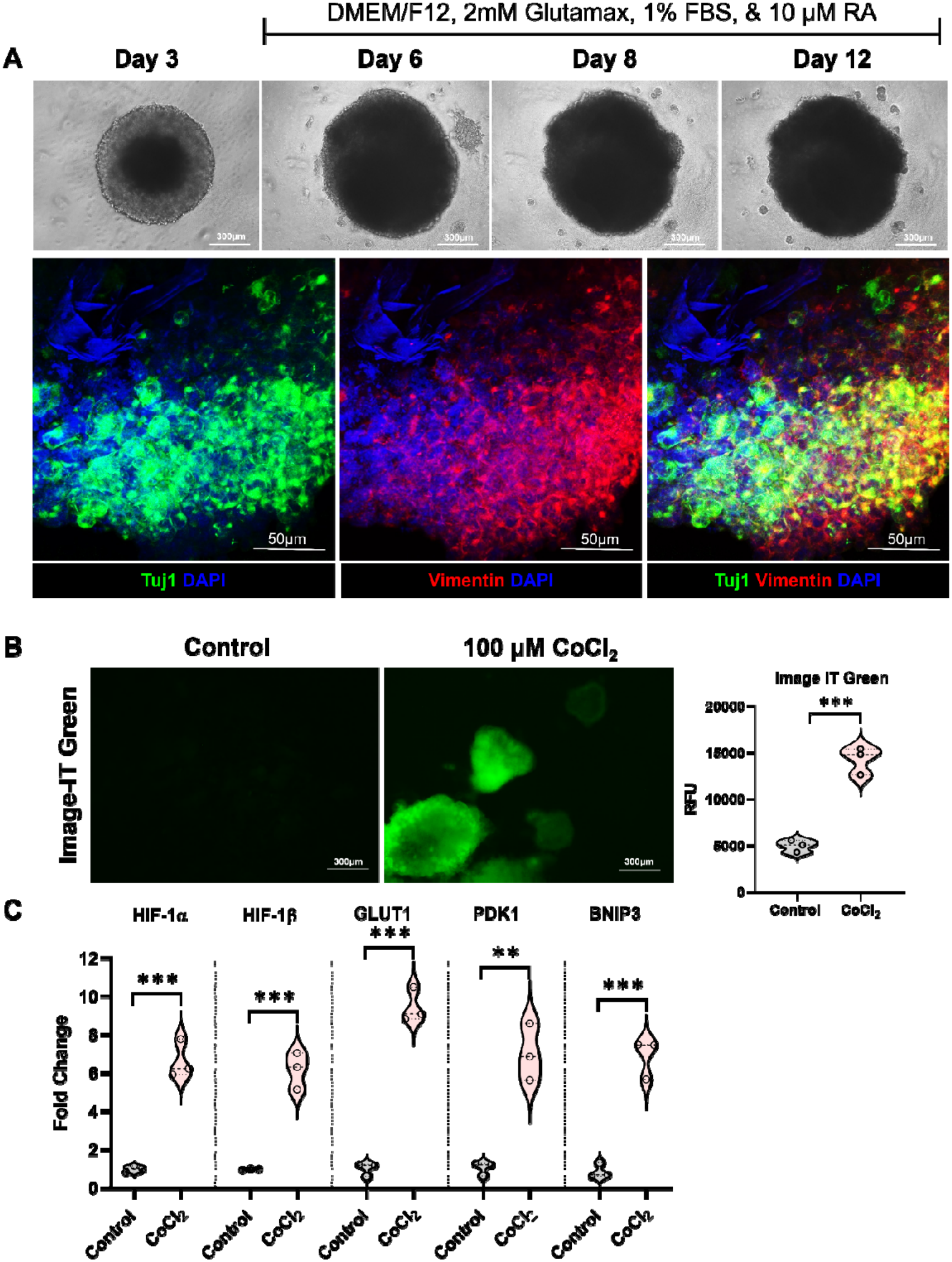
Formation, Characterization and Hypoxia Validation in 3D Neurospheres. **A**. The upper panel shows temporal profiling of neurospheres starting from Day 3 – Day 12. Lower panel shows fluorescence imaging of Tuj1 and vimentin in neurospheres. **B**. Representative fluorescence images and quantification (violin plot) of image-IT green hypoxia reagent in 3D differentiated neurospheres upon treatment with 100 μM CoCl_2_ for 48 h. **C**. Gene expression analysis of 3D differentiated neurospheres showing quantification of hypoxia related genes post treatment. **P < 0.01, \*\*\**P* < 0.001. Data are represented as mean ± SD (n=3).

To establish an optimized concentration of CoCl_2_ for inducing hypoxia, 2D monolayer differentiated SH-SY5Y cells were treated with increasing concentration of CoCl_2_ (50-500 μM) for 48 hours. Cell viability was assessed by MTT assay. The data showed significant decrease in cell viability in a dose-dependent manner. An optimum concentration was selected on the basis that it induces hypoxia with minimal cytotoxicity. Therefore, 100 μM dose was selected for further experiments to model hypoxia in neurospheres (**Fig S1**). Furthermore, we tested whether CoCl_2_ produced hypoxia-like cellular milieu, we stained the 3D neurospheres with Image-IT green hypoxia reagent after 100 μM CoCl_2_ treatment. CoCl_2_ treated neurospheres demonstrated a three-fold increase in fluorescence signals in comparison to control neurospheres (**Fig 1B**). Moreover, we investigated the transcript levels of hypoxia-response genes such as hypoxia-inducible factor-1α (HIF-1α), hypoxia-inducible factor-1β (HIF-1β), glucose transporter 1 (GLUT1), phosphoinositide-dependent protein kinase-1 (PDK1) and BCL2/adenovirus E1B 19 kDa protein-interacting protein-3 (BNIP3) upon 100 μM CoCl_2_ treatment. 100 μM CoCl_2_ treated neurospheres resulted in significant upregulation of all these hypoxia-response genes (**Fig 1C**). These findings show successful establishment of hypoxia-like cellular milieu upon treatment with CoCl_2_.

### 3.2 Hypoxia induces mitochondrial ROS formation and oxidative stress

Hypoxia induces mitochondrial stress and ROS generation by disrupting the electron transport chain. We further evaluated the hypoxia-induced oxidative stress and mitochondrial superoxide production using MitoSox Red and H_2_DCFDA. The fluorescence levels were significantly increased to three times in CoCl_2_ treated neurospheres with respect to control. Moreover, we assessed mitochondrial membrane potential by JC-1, which was reduced significantly after hypoxia induction (**Fig 2A**). Subsequently, biochemical assays were conducted to evaluate antioxidants, including GSH, SOD, catalase, along with oxidative stress markers such as MDA and Nitrite. We observed a significant decline in GSH, SOD and catalase levels, while increase in oxidative stress levels as indicated by elevated MDA and Nitrite in CoCl_2_ treated neurospheres (**Fig 2B-C**).

**Figure 2:**
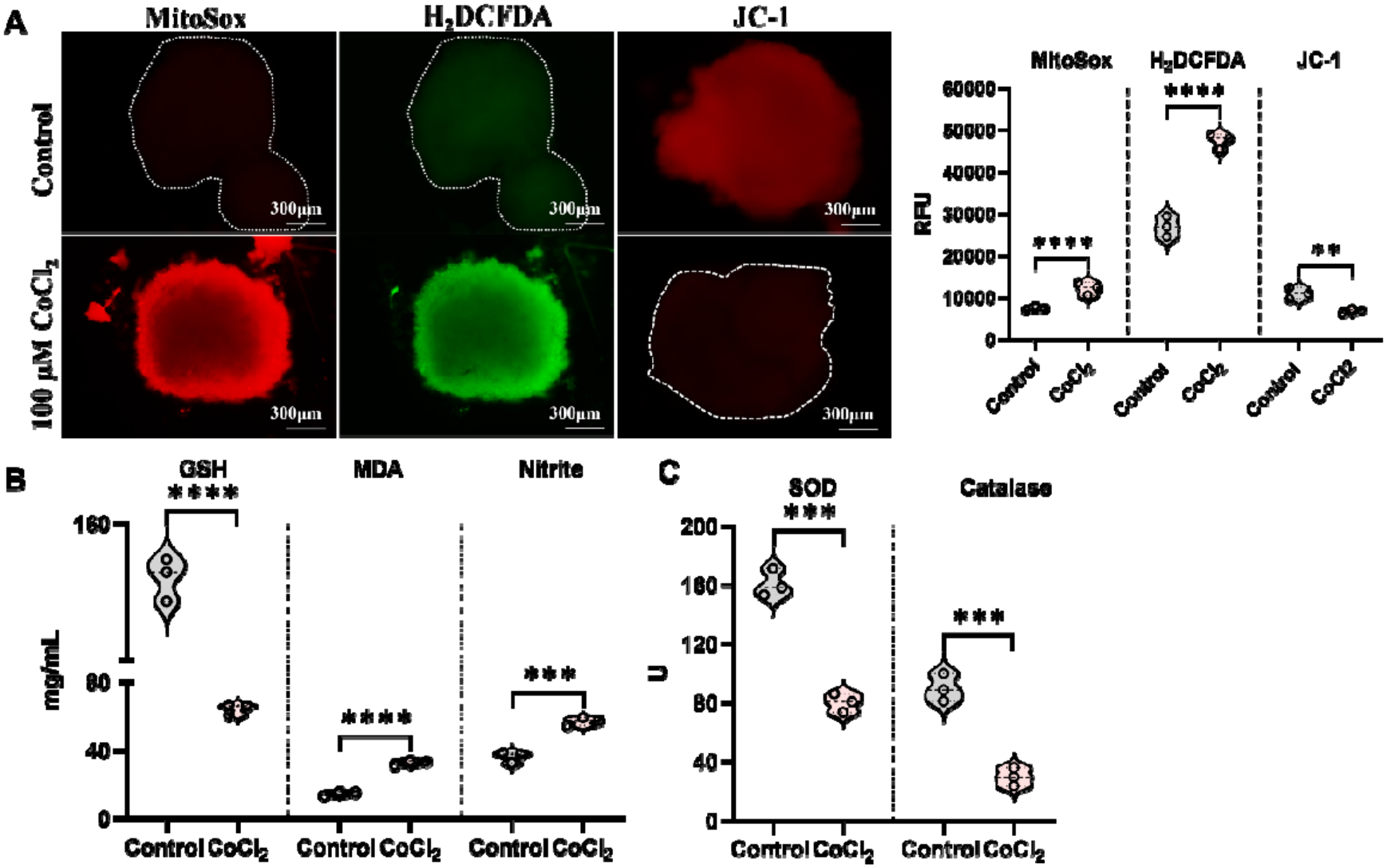
Hypoxic stress induces ROS and mitochondrial damage. **A**. Fluorescence Images of MitoSox, H_2_DCFDA and JC-1 staining in 3D differentiated neurospheres treated with 100 μM CoCl_**2**_ for 48 h. Violin plot on the right represents quantification of the fluorescence intensity, expressed as RFU. **B**. Violin plot showing levels of cellular oxidative stress markers, measuring levels of GSH, MDA, Nitrite in supernatant, are expressed as mg/ml. **C**. Levels of enzymatic antioxidant markers SOD and catalase in 3D differentiated neurospheres, expressed as unit (U). ** P < 0.01, *** P < 0.001, \*\*\*\**P* < 0.0001. Data are represented as mean ± SD (n=3).

### 3.3 Mitochondrial ROS induces calcium dysfunction and cellular injury in 3D Neurospheres

Neuronal stress induces progressive dysregulation of calcium signalling, leading to cell death. Therefore, we investigated the alternations in intracellular calcium (Ca^2+^) by staining the neurospheres with Fluo-4 AM, which showed a significant increase in fluorescence signals, indicating intracellular accumulation. Moreover, fluorescence levels also increased spontaneously with respect to time (**Fig 3A**). The oxidative stress and calcium dysregulation further lead to cellular injury. Therefore, to evaluate cell membrane integrity and cytotoxicity, LDH assay was performed and we observed a significant increase in LDH activity in CoCl_2_ treated neurospheres in comparison to control group (**Fig 3B**). Furthermore, to determine fragmentation of DNA, TUNEL assay was performed and it showed 34.87±19.49% cell death in CoCl_2_ treated neurospheres, indicating increased neuronal death.

**Figure 3.**
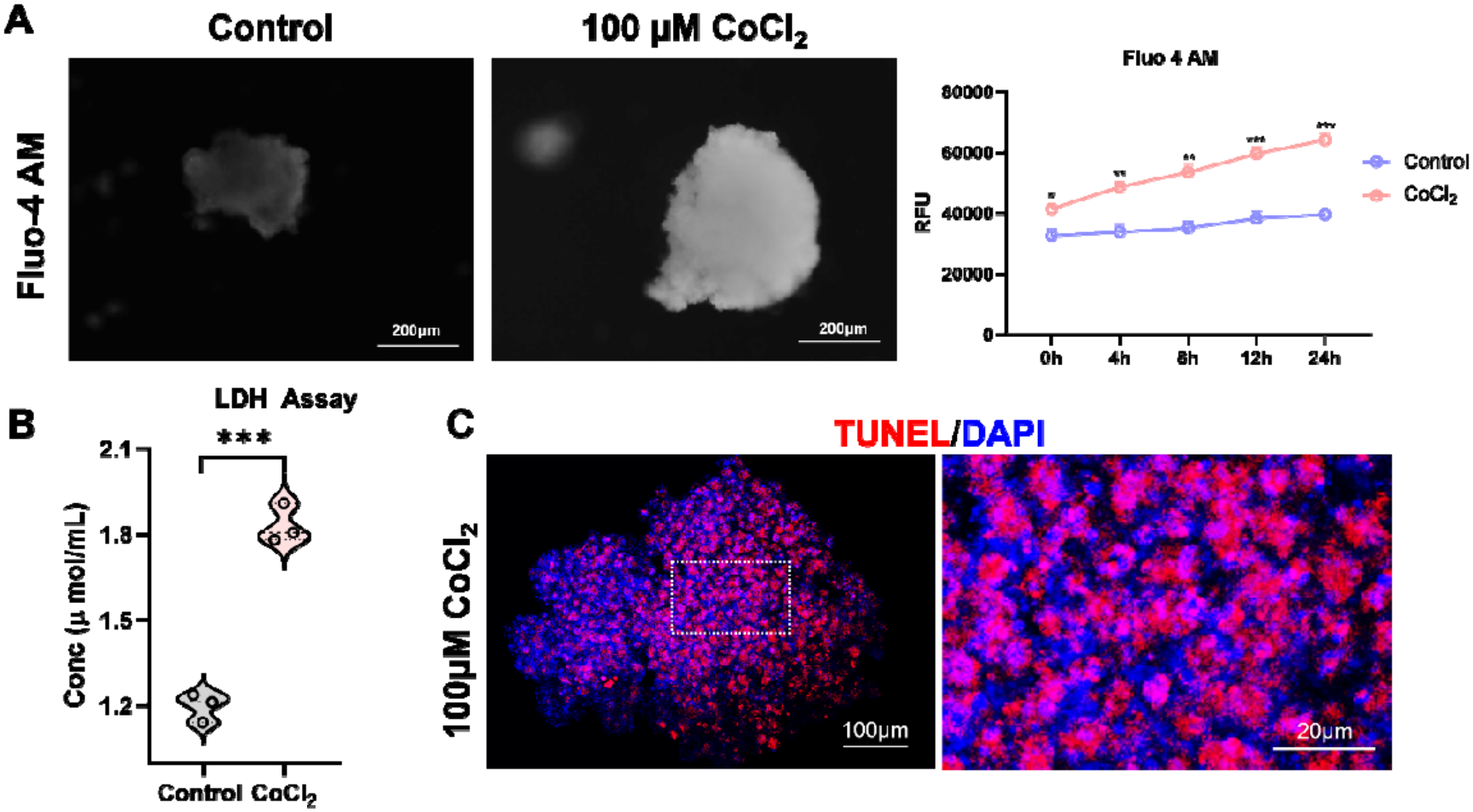
Effects of CoCl_2_-Induced Hypoxia on Calcium Signaling and cell death in 3D Differentiated Neurospheres. **A**. Calcium Imaging of 3D differentiated neurospheres upon treatment with Fluo-4 AM. The 3D differentiated neurospheres were pretreated with 0 or 100 μM CoCl_2_ for 48 h before treatment with Fluo-4 AM. Quantification was done every 4h using spectrofluorometer. Units were expressed as RFU. **B**. Violin plot showing cytotoxicity evaluation via LDH assay, *p<0.05, **P<0.01, ***p< < 0.001. Data are represented as mean ± SD (n=3). **C**. Fluorescence microscopy of apoptosis using the TUNEL assay.

## 4. Discussion

The human neuroblastoma cell line SH-SY5Y is a subclone of SK-N-SH (Shipley et al., 2016), which have two cell types, N-type (Neuroblast), S-type (Substrate-adherent) and I-type (Intermediate) (Bell et al., 2013). We cultured the SH-SY5Y cells in ultra-low attachment plates and differentiated them using serum deprivation and RA, widely known to possess strong growth inhibiting and differentiation promoting properties (Kovalevich and Langford, 2013; Shipley et al., 2016). During the initial days of spheroid production, the central core was promoting cellular aggregation through cell-cell adhesion. The development of neurite protrusions in neurons and achieving neuronal morphology are characteristic feature of differentiated SH-SY5Y cells (Murugappan et al., 2024). We also observed the neurite extensions during the differentiation of SH-SY5Y cells and the neurospheres maintained their structure throughout the differentiation. Previous studies have reported that mature differentiated SH-SY5Y cells show prominent upregulation of TuJ1 and vimentin (Prisacar et al., 2025), which showed enhanced expression in our system.

Hypoxia is the state where cells are exposed to oxygen deficiency, which disrupts the cellular homeostasis (Della Rocca et al., 2022). We have previously demonstrated the use of Image-IT green reagent in demonstrating hypoxia (Ravi et al., 2023). CoCl_2_ stabilizes HIF-1α by inhibiting the hydroxylation and permitting the accumulation of HIF-1α, which translocate to the nucleus and transcriptionally activates hypoxia response genes such as VEGF-A, PDK1, BNIP3, GLUT1 etc. (Jones et al., 2013). Under hypoxic conditions, all these genes are known to be elevated (Choudhry and Harris, 2018). Our results showed upregulation of hypoxia response genes, which demonstrated the establishment of hypoxia-like cellular milieu in neurospheres.

Hypoxia disrupts mitochondrial ETC specifically at the mitochondrial complex [, causing the ubisemiquinone to leak onto oxygen (O_2_), leading to mitochondrial superoxide (O_2_^-^) generation. Further, superoxide is dismutated to H_2_O_2_ by mitochondrial SOD, which results in generation of ROS and damage mitochondria (Alva et al., 2024; Guzy and Schumacker, 2006; Li and Jackson, 2002). In our experiments, Mitosox and H_2_DCFDA showed increased generation of mitochondrial superoxides and ROS in CoCl_2_ treated neurospheres. Also, JC-1 showed similar results indicating impairment in mitochondrial flux, supporting hypoxia-induced mitochondrial dysfunction. SOD, GSH and Catalase are often associated with anti-oxidant (Romero-Puertas and Sandalio, 2016), along with oxidative stress markers MDA and nitrite. In the mitochondria, during the increased ROS production, SOD dismutase the mitochondrial superoxides to hydrogen peroxide, while catalase reduces H_2_O_2_ to H_2_0 and O_2_, but the catalase content is low in body and some amount of GSH is needed to maintain redox balance. During the oxidation, GSH is oxidized to GSSH by enzyme GSH-P_x_ and H_2_O_2_ is reduced to H_2_O (Georgiou-Siafis and Tsiftsoglou, 2023). ROS acts as oxidizing agent and during ROS generation, nitric oxide reacts rapidly with ROS and forms number of reactive nitrogen species (RNS) such as nitrogen dioxide (NO_2_), which further degrades into nitrite and nitrate (Romero-Puertas and Sandalio, 2016). ROS formation affects the mitochondrial membrane, causing lipid peroxidification and produces MDA (Prijanti et al., 2019). We observed alterations in GSH, SOD and catalase indicating decreased metabolism of H_2_O_2_, while oxidative stress markers were upregulated i.e. MDA indicating enhanced lipid peroxidification as result of ROS generation and Nitrite as indicating nitric oxide metabolism by ROS. Ultimately, all these findings indicated impaired redox homeostasis by compromised antioxidant defense and increased oxidative stress in CoCl_2_ treated neurospheres.

Hypoxia induces intracellular imbalances such as elevated intracellular Ca^2+^ levels, mitochondrial dysfunction and increased ROS production which leads to apoptosis. Activation of BCL-2 family, a proapoptotic factor serves an initiation for apoptotic signalling. These proapoptotic factors induce mitochondrial outer membrane permeability (MOMP), followed by release of cytochrome-C and caspase cascade subsequently, these results in Ca^2+^ channel dysregulation, leading to intracellular Ca^2+^ accumulation and promoting apoptotic signalling (Ye, 2026). In our work, the hypoxic model exhibited increased intracellular Ca^2+^ deposition, which indicates that the impaired homeostasis is often associated with hypoxia. During the cell damage or death, LDH is released in the extracellular environment which serves as marker for cell damage and membrane integrity (Cummings and Schnellmann, 2004), our results showed significant increase in LDH levels in neurospheres treated with CoCl_2_. Furthermore, Apoptosis is characterized by activation of caspase, chromatin condensation and DNA fragmentation by an endonuclease enzyme (Bortner et al., 1995; Mustafa et al., 2024). TUNEL assay demonstrated a prominent signal of fragmented DNA, which indicates apoptosis of cells in neurosphere pretreated with CoCl_2_.

In conclusion, this study elucidates that hypoxic stress in 3D neurospheres increases mitochondrial dysfunction and generation of ROS, leading to increased intracellular calcium accumulation and increased neuronal death. This reflects that use of novel drugs like calcium inhibitors and antioxidants might reverse these detrimental changes and hence can be employed as a combination therapy for stroke treatment.

## Acknowledgments

We acknowledge the funding support to A.K. The work is supported by the Centre of Excellence for Anti-Viral and Anti-Bacterial Drug Discovery and Development at NIPER SAS Nagar (Mohali). The authors acknowledge the Department of Pharmaceuticals, Government of India, New Delhi for financial support under 4244 schemes of promotion of Research and Innovation in Pharma Med-Tech (PRIP).

## References

Ahmed, S., Tripathy, R.K., Pande, A.H., Sharma, S.S., 2025. Neuroprotective potential of ApoE-mimetic peptide (ApoEFrag) in stroke models: Neurobehavioural and mechanistic study. Int. J. Biol. Macromol. 304. 10.1016/j.ijbiomac.2025.140790

Alva, R., Wiebe, J.E., Stuart, J.A., 2024. Revisiting reactive oxygen species production in hypoxia. Pflugers Arch. 10.1007/s00424-024-02986-1

Bell, N., Hann, V., Redfern, C.P.F., Cheek, T.R., 2013. Store-operated Ca2+ entry in proliferating and retinoic acid-differentiated N- and S-type neuroblastoma cells. Biochim. Biophys. Acta Mol. Cell Res. 1833, 643–651. 10.1016/j.bbamcr.2012.11.025

Bortner, C.D., Oldenburg, N.B.E., Cidlowski, J.A., 1995. The role of DNA fragmentation in apoptosis. Trends Cell Biol. 5, 21–26. 10.1016/S0962-8924(00)88932-1

Chen, W., Zhang, H., Li, Z., Deng, Q., Wang, M., Chen, Y., Zhang, Y., 2024. Effects of edaravone dexborneol on functional outcome and inflammatory response in patients with acute ischemic stroke. BMC Neurol. 24. 10.1186/s12883-024-03712-1

Choudhry, H., Harris, A.L., 2018. Advances in Hypoxia-Inducible Factor Biology. Cell Metab. 10.1016/j.cmet.2017.10.005

Cummings, B.S., Schnellmann, R.G., 2004. Measurement of Cell Death in Mammalian Cells. Curr. Protoc. Pharmacol. 25. 10.1002/0471141755.ph1208s25

Della Rocca, Y., Fonticoli, L., Rajan, T.S., Trubiani, O., Caputi, S., Diomede, F., Pizzicannella, J., Marconi, G.D., 2022. Hypoxia: molecular pathophysiological mechanisms in human diseases. J. Physiol. Biochem. 10.1007/s13105-022-00912-6

Gala, C.K., Sandeep Pande, A.H., Sharma, S.S., 2025. Bispecific domain antibody attenuates airway hyperresponsiveness and pulmonary inflammation in ovalbumin-lipopolysaccharide induced asthma model by inhibiting IL-23 and TNF-α. Pulm. Pharmacol. Ther. 88. 10.1016/j.pupt.2025.102347

Georgiou-Siafis, S.K., Tsiftsoglou, A.S., 2023. The Key Role of GSH in Keeping the Redox Balance in Mammalian Cells: Mechanisms and Significance of GSH in Detoxification via Formation of Conjugates. Antioxidants. 10.3390/antiox12111953

Guzy, R.D., Schumacker, P.T., 2006. Oxygen sensing by mitochondria at complex III: The paradox of increased reactive oxygen species during hypoxia, in: Experimental Physiology. Blackwell Publishing Ltd, pp. 807–819. 10.1113/expphysiol.2006.033506

Jones, S.M., Novak, A.E., Elliott, J.P., 2013. The role of HIF in cobalt-induced ischemic tolerance. Neuroscience 252, 420–430. 10.1016/j.neuroscience.2013.07.060

Kovalevich, J., Langford, D., 2013. Considerations for the use of SH-SY5Y neuroblastoma cells in neurobiology. Methods in Molecular Biology 1078, 9–21. 10.1007/978-1-62703-640-5_2

Kumar, A., Cheng, T., Song, W., Cheuk, B., Yang, E., Yang, L., Xie, Y., Du, Y., 2020. Two-step induction of trabecular meshwork cells from induced pluripotent stem cells for glaucoma. Biochem. Biophys. Res. Commun. 529, 411–417. 10.1016/j.bbrc.2020.05.225

Li, C., Jackson, R.M., 2002. Reactive species mechanisms of cellular hypoxia-reoxygenation injury. American Journal of Physiology-Cell Physiology 282, C227–C241. 10.1152/ajpcell.00112.2001

Li, C., Luo, Y., Li, S., 2026. Mechanistic insights of neuronal death and neuroprotective therapeutic approaches in stroke. Neural Regen. Res. 21, 869–886. 10.4103/NRR.NRR-D-24-01324

McCabe, R.M., Hurley, L., Pull, K., Jadavji, N.M., 2026. Immunotherapies for Ischemic Stroke Patients: Current Status and Future Directions. Medical sciences. 10.3390/medsci14010111

Murugappan, S., Mali, A., Sandbhor, P., Thorat, N., 2024. Glioblastoma– Neuroblastoma co-cultured multicellular spheroid model for evaluating Temozolomide response. 10.1101/2024.11.11.622957

Mustafa, M., Ahmad, R., Tantry, I.Q., Ahmad, W., Siddiqui, S., Alam, M., Abbas, K., Moinuddin Hassan, M.I., Habib, S., Islam, S., 2024. Apoptosis: A Comprehensive Overview of Signaling Pathways, Morphological Changes, and Physiological Significance and Therapeutic Implications. Cells. 10.3390/cells13221838

Prijanti, A.R., Iswanti, F.C., Ferdinal, F., Jusman, S.W.A., Soegianto, R.R., Wanandi, S.I., Sadikin, M., 2019. Hypoxia increased malondialdehyde from membrane damages is highly correlated to HIF-1α but not to renin expression in rat kidney, in: IOP Conference Series: Earth and Environmental Science. Institute of Physics Publishing. 10.1088/1755-1315/217/1/012062

Prisacar, M., Esser, S., Hausherr, M., Karacora, B., Vyushkova, Y., Eisenacher, M., Grugel, R., Marcus, K., Eggers, B., 2025. Systematic Analysis of SH-SY5Y Differentiation Protocols and Neuronal Subtype Abundance. Cell. Mol. Neurobiol. 45, 104. 10.1007/s10571-025-01627-0

Qin, C., Yang, S., Chu, Y.-H., Zhang, H., Pang, X.-W., Chen, L., Zhou, L.-Q., Chen, M., Tian, D.-S., Wang, W., 2022. Signaling pathways involved in ischemic stroke: molecular mechanisms and therapeutic interventions. Signal Transduct. Target. Ther. 7, 215. 10.1038/s41392-022-01064-1

Ravi Kumar, A., Bhattacharyya, S., Singh, J., 2023. Thiol reductive stress activates the hypoxia response pathway. EMBO J. 42. 10.15252/embj.2023114093

Ren, H., Liu, Y., Zhao, M., Shen, H., Nie, S., Gao, X., Huang, Y., 2025. Stroke: Epidemiology, Risk Factors, Signaling Pathways, and Clinical Management. MedComm (Beijing). 6. 10.1002/mco2.70558

Rodrigues Salles, G., Granato, A.E.C., Viero, F.T., Pacheco-Soares, C., Ferreira, S.T., Porcionatto, M., Ulrich, H., 2025. Self-assembly and 3D Bioprinting of Neurospheres and Evaluation of Caffeine and Photobiomodulation Effects in an Alzheimer’s Disease In Vitro Model. Stem Cell Rev. Rep. 21, 988–1000. 10.1007/s12015-025-10850-7

Romero-Puertas, M.C., Sandalio, L.M., 2016. Nitric oxide level is self-regulating and also regulates its ROS partners. Front. Plant Sci. 10.3389/fpls.2016.00316

Shipley, M.M., Mangold, C.A., Szpara, M.L., 2016. Differentiation of the SH-SY5Y human neuroblastoma cell line. Journal of Visualized Experiments 2016. 10.3791/53193

Tripathi, V.K., Subramaniyan, S.A., Hwang, I., 2019. Molecular and Cellular Response of Co-cultured Cells toward Cobalt Chloride (CoCl2)-Induced Hypoxia. ACS Omega 4, 20882–20893. 10.1021/acsomega.9b01474

Vaidya, B., Roy, I., Sharma, S.S., 2022. Neuroprotective Potential of HC070, a Potent TRPC5 Channel Inhibitor in Parkinson′s Disease Models: A Behavioral and Mechanistic Study. ACS Chem. Neurosci. 13, 2728–2742. 10.1021/acschemneuro.2c00403

Ye, Y., 2026. Molecular mechanisms of hypoxia-mediated mitochondrial dysfunction and cell death: A review. Asian Journal of Agriculture and Biology. 10.35495/ajab.2025.169

