## Supplementary Figure 1 for "Hypoxia Induces Neuronal Cell Death via Mitochondrial Damage and Calcium Dysregulation"

*Correspondence: [ajaykumar@niper.ac.in](mailto:ajaykumar@niper.ac.in)

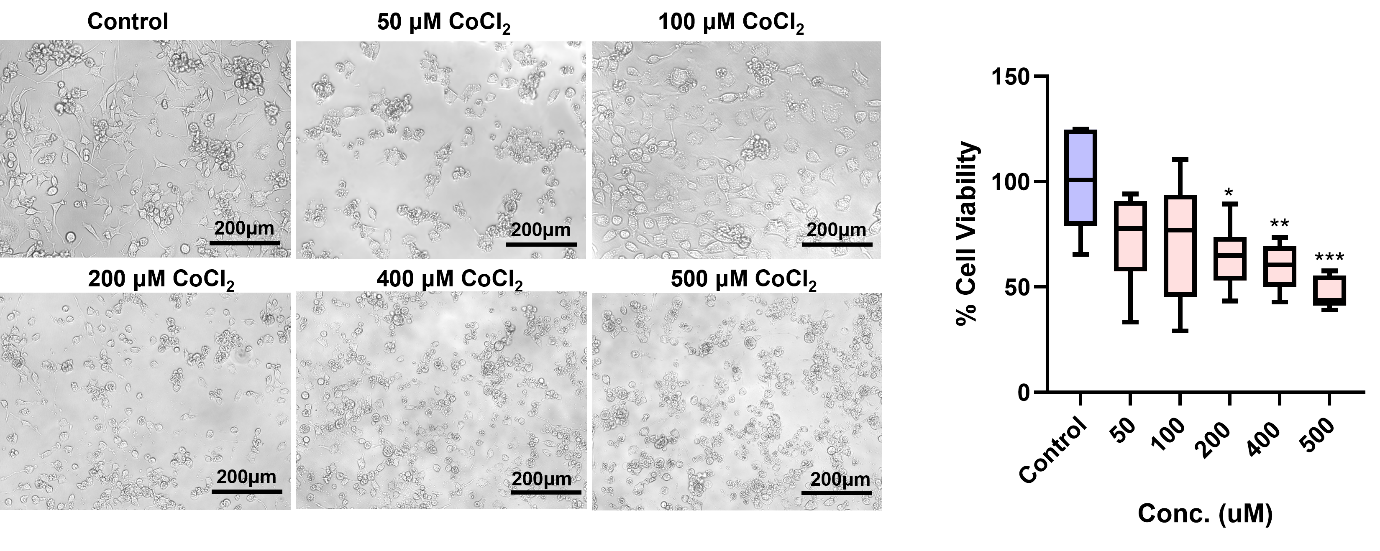
**Figure S1. Effects of CoCl_2_-Induced Hypoxia on Morphology and Cell Viability inSH-SY5Y cells differentiated into neuronal-like-phenotype. A.** Brightfield microscopy images of differentiated SH-SY5Y cells. **B.** Box plot showing % cell viability in SHSY5Y 2D cultured cells after CoCl2 treatment. *p<0.05, **P<0.01, ***p< < 0.001. Data are represented as mean ± SD.
